# Prime editing validates the major functional variant of the flowering time gene *Photoperiod-H1* in barley

**DOI:** 10.64898/2026.11.30.770425

**Authors:** Shanda Liu, Gabriele Buchmann, Thea Rütjes, Ganiyat Akinade, Midori Mitterlechner, Agatha Walla, Maria von Korff

**Author notes:** **Correspondence:** Maria von Korff. **Email of other authors:**.

## Abstract

Prime editing enables to uncover the functional significance of natural genetic variation and harnessing it for crop improvement. The natural *ppd-H1* haplotype of the barley photoperiod-response gene *Ppd-H1* selected in European spring barley has pleiotropic effects on developmental timing, shoot and spike architecture, and stress susceptibility. Several linked non-synonymous polymorphisms have been proposed as the functional variants, but their individual contributions to these pleiotropic effects remain unresolved. *In silico* structural analyses suggested a natural glycine-to-tryptophan change (G659W) within the conserved CCT domain as a primary candidate for altering Ppd-H1 function. Using the PE5max prime-editing system, we introduced the corresponding G-to-T nucleotide substitution into a wild-type *Ppd-H1* allele introgressed into the spring barley cultivar Golden Promise. The resulting Ppd-H1^G659W^ line reconstituted the pleiotropic effects associated with the natural *ppd-H1* variant, including delayed inflorescence development and flowering, and reduced spike fertility under both control and elevated temperatures. Ppd-H1^G659W^ caused a strong downregulation of the florigen *FLOWERING LOCUS T1* (*FT1*) but did not alter diurnal expression of core clock genes. Together, these findings provide direct experimental evidence that G659W is the major pleiotropic variant within the natural *ppd-H1* allele and highlight the potential of prime editing in targeted allele transfer for crop improvement.

**Highlights:** Precise, heritable prime editing reveals that a single natural nucleotide substitution in *Ppd-H1* alters shoot and inflorescence development and stress susceptibility in barley.

## Introduction

The *Photoperiod-H1* (*Ppd-H1*) locus is a major regulator of flowering time under long photoperiods in barley (Turner et al., 2005). Wild barley and many winter cultivars carry a wild-type *Ppd-H1* allele that accelerates flowering under long-day (LD) conditions. In European spring barley, a natural *ppd-H1* variant that delays flowering under LD conditions was selected, presumably as an adaptation to long growing seasons (Turner et al., 2005). Beyond its effects on flowering time, the natural *ppd-H1* allele has additional pleiotropic effects, promoting leaf number and size, tillering and increasing floret number per spike, while negatively affecting spike fertility and stress resilience (Digel et al., 2015; Digel et al., 2016; Ejaz and von Korff, 2016; Gol et al., 2020; Lan et al., 2025).

Under LD conditions, Ppd-H1 promotes the expression of the florigen *FLOWERING LOCUS T1* (*FT1*) and accelerates inflorescence development, whereas the natural *ppd-H1* variant is associated with reduced *FT1* expression and delayed inflorescence development (Turner et al., 2005; Digel et al., 2015). *Ppd-H1* encodes a pseudo-response regulator (PRR) from the circadian clock (Turner et al., 2005). Several studies have shown that the natural *ppd-H1* variant does not affect the expression patterns of core clock genes (Campoli et al., 2012; Lan et al., 2025). However, a recent study reported that CRISPR-induced early frameshift mutations in the *Ppd-H1* pseudo-receiver domain perturb core clock transcriptional oscillations (Tezuka et al., 2024), suggesting that natural missense variants and complete loss-of-function mutations may affect different aspects of Ppd-H1 activity.

The natural *ppd-H1* haplotype is characterized by several non-synonymous substitutions, including G659W (SNP22) within the highly conserved CONSTANS, CONSTANS-LIKE, and TOC1 (CCT) domain (Turner et al., 2005; Sharma et al., 2025). However, the functional significance of this polymorphism has not yet been experimentally validated. Furthermore, it remains unclear whether the pleiotropic effects associated with the natural *ppd-H1* allele can be attributed predominantly to this amino acid substitution or whether other non-synonymous mutations also contribute.

In this study, we first examined the sequence divergence between the wild-type *Ppd-H1* allele from the winter cultivar Igri and the mutant *ppd-H1* allele from the spring cultivar Golden Promise, and the potential impact of the G659W substitution within the CCT domain on Ppd-H1 structure and function. We then used prime editing to introduce G659W into the Igri *Ppd-H1* allele introgressed into the Golden Promise background. By combining phenotyping and gene expression analyses, we show that G659W is sufficient to reconstitute the pleiotropic effects associated with the natural *ppd-H1* haplotype, providing direct functional evidence for its major contribution to natural *Ppd-H1* variation. Furthermore, our work demonstrates the utility of prime editing for functional validation and targeted allele replacement in an important agronomic gene.

## Materials and Methods

### *In silico* protein structure analysis using AlphaFold

The coding DNA sequence (CDS) and amino acid sequence of wild-type *Ppd-H1* (HORVU.IGRI.PROJ.2HG00096370) from the winter barley cultivar Igri and the mutant allele from the spring barley cultivar Golden Promise (HORVU.GOLDEN_PROMISE.PROJ.2HG00097010) were retrieved from the PanBARLEX database (https://panbarlex.ipk-gatersleben.de/) (Jayakodi et al., 2024). Three-dimensional structures of the wild-type Ppd-H1 and the G659W variant were predicted using the AlphaFold Server (https://alphafoldserver.com/) (Abramson et al., 2024). Amino acid positions are numbered according to the Ppd-H1 protein sequence from Igri. Prediction confidence was evaluated using the per-residue predicted local distance difference test (plDDT) scores, ranging from 0 to 100, with higher values indicating greater confidence in the predicted local structure.

### Plant materials and growth conditions

Four barley genotypes were used in this study: Golden Promise (GP); Golden Promise-fast (GP-fast), generated by introgressing the wild-type *Ppd-H1* allele from Igri into GP (Gol et al., 2020; Buchmann et al., 2026); a CRISPR-induced *Ppd-H1* loss-of-function mutant (*ppd-h1.1*) in the GP-fast background (Lan et al., 2025); the prime-edited line Ppd-H1^G659W^ generated in this study.

For main shoot apex (MSA) dissections and leaf sampling for gene expression analysis, plants were cultivated in QuickPot 96T trays (HerkuPlast Kubern GmbH, Germany). For the analysis of macroscopic shoot and inflorescence development and morphology, plants were grown individually in 11 × 11 × 12 cm pots. Pots and trays were filled with Einheitserde ED73 substrate (Einheitserde Werkverband e.V., Germany) supplemented with 7 % sand and 4 g L^−1^ Osmocote Exact Hi End (3 - 4 M, 4th generation; ICL Group Ltd., UK). Following sowing, seeds were stratified at 4 °C for three days and then transferred to climate-controlled growth chambers under long-day conditions (16 h light/8 h dark). Day and night temperatures were set to 20 °C and 16 °C (control) or 28 °C and 24 °C (elevated temperature), respectively. The photosynthetic photon flux density during the light period was 250 µmol m^−2^ s^−1^.

### Vector construction and plant transformation

The binary vector constructs used for introducing the desired substitution were based on the PE5max system (Jiang et al., 2022). Two prime editing guide RNAs (pegRNAs) were designed and introduced into the PE5max backbone following a protocol described by Gupta et al. (2023). The binary constructs were co-transformed with the helper plasmid *pVIS-VIR2* into *Agrobacterium tumefaciens* strain LBA4404.

Barley transformation using immature embryos was performed according to a previously described protocol (Hensel et al., 2008), with minor modifications. Immature embryos (1.5-2 mm) were isolated and inoculated with *Agrobacterium* carrying the respective prime-editing construct, and co-cultivated for three days. Subsequent callus induction, shoot regeneration, and rooting were performed as described previously (Buchmann et al., 2026). Regenerated plantlets were screened by PCR for T-DNA presence targeting the *Cas9* cassette as a marker using the following primers: Forward, 5’ – GAGAGGATGAAGAGGATCGA – 3’ and Reverse, 5’ – GGAGACGAGCTTTGACTTCA – 3’.

Transgene-positive plants were then genotyped at the *Ppd-H1* locus to identify individuals carrying the desired nucleotide substitution using the following primers: Forward, 5’ – GGTGGCGTCGACAAAAGAAG – 3’ and Reverse, 5’ – CAGGGAGCACTTCACCGTAG – 3’.

### Phenotypic analysis

Developmental progression of the MSA was assessed using the Waddington scale (Waddington et al., 1983) under control and elevated temperatures. Flowering time was determined as the number of days after emergence (DAE) until awn tipping of the main culm (Zadoks stage 49) (Zadoks et al., 1974). At maturity, yield-related traits including number of fertile tillers per plant, spike length, final floret number per spike, and grain number per spike were recorded. Spike fertility was calculated as grain number divided by final floret number per spike. Measurements were collected from 7-12 individual plants per genotype, with 3-6 representative spikes sampled per plant.

### Gene expression analysis

Leaf tissues were harvested two weeks after emergence (WAE) at 4-hour intervals over a 24-hour light (ZT0 – ZT16)/dark (ZT16 – ZT0) cycle. 3-4 biological replicates were collected per genotype and time point. For each replicate, the middle section of the youngest fully expanded leaf was collected, immediately frozen in liquid nitrogen, and stored at -80 °C until RNA extraction.

Total RNA was extracted using the RNeasy Plant Mini Kit (Qiagen, Germany) according to the manufacturer’s protocol. cDNA was synthesized from 2 µg RNA using the ProtoScript II First Strand cDNA Synthesis Kit (NEB). Transcript levels were quantified by reverse transcription quantitative PCR (RT-qPCR) using a LightCycler 480 (Roche) with gene-specific primers. Amplification specificity was verified by melt-curve analysis, and no-template controls were included in each run. Two technical replicates were analyzed for each biological replicate and averaged before statistical analysis. Relative transcript levels of target genes were normalized using the geometric mean of two reference genes: *HvACTIN* and *GAPDH* (*glyceraldehyde 3-phosphate dehydrogenase*).

Primers used for RT-qPCR are as follows: HvACTIN_Forward, 5’ – CGTGTTGGATTCTGGTGATG – 3’ and HvACTIN_Reverse, 5’ – AGCCACATATGCGAGCTTCT – 3’; GAPDH_Forward, 5’ – GTGAGGCTGGTGCTGATTACG – 3’ and GAPDH_Reverse, 5’ – AGTGGTGCAGCTAGCATTTGAGAC – 3’; LHY_Forward, 5’ – CCTGGAATTGGAGATGGAGA – 3’ and LHY_Reverse, 5’ – TGAGCATGGCTTCTGATTTG – 3’; PRR1_Forward, 5’ – GAGCATAGCATGGCACTTCA – 3’ and PRR1_Reverse, 5’ – TGTCTTTCCTCGGAAATTGG – 3’; Ppd-H1_Forward, 5’ – GATGGATTCAAAGGCAAGGA – 3’ and Ppd-H1_Reverse, 5’ – GAACAATTGGCTCCTCCAAA – 3’; FT1_Forward, 5’ – GGTAGACCCAGATGCTCCAA – 3’ and FT1_Reverse, 5’ – TCGTAGCACATCACCTCCTG – 3’.

### Statistical analysis

Statistical tests were performed in R (v. 4.5.1) (R Core Team, 2025). MSA developmental progression under control and elevated temperatures was visualized using locally estimated scatterplot smoothing (LOESS) curves with 95% confidence intervals (Fig. 2C, S3B). Significant differences in flowering time (Fig. 2B, S3A), number of fertile tillers per plant (Fig. 2E), spike length (Fig. 2G), floret number per spike (Fig. 2H), spike fertility (Fig. 2I, S3C), and gene expression (Fig. 2J-M), were tested with a one-way ANOVA (function *aov*) and subsequent Tukey’s HSD (function *TukeyHSD* from library *multcompView*, v. 0.1.10), with a significance threshold of *P* ≤ 0.01. Graphs were generated using ggplot2 (v. 3.5.2) (Wickham and Sievert, 2009).

## Results and Discussion

### *In silico* analyses suggest that G659W may impair Ppd-H1 - DNA interaction

Alignment of the two major *Ppd-H1* alleles represented by the sequences from Golden Promise and Igri revealed seven non-synonymous SNPs and one INDEL, the latter resulting in the deletion of two amino acids outside the PRR and CCT domains in Golden Promise (Fig. S1). None of these sequence variations were located in or near the conserved pseudo-receiver domain, while a G659W substitution was located in the conserved CCT domain and an A670T substitution was identified immediately downstream of this domain (Fig. S1).

Sequence alignment of CCT domains of the barley, wheat (Ppd-D1, TraesCS2D02G079600) and rice (OsPRR37, Os07g0695100) Ppd1 homologs, together with two structurally characterized CCT-domain proteins (HD1, Os06g0275000; AtCO, AT5G15840) suggested that G659 is located within loop 2 of the DNA recognition element (DRE) (Fig. S2A), a region involved in DNA minor groove recognition (Shen et al., 2020; Lv et al., 2021). Structural analysis of rice HD1 demonstrated that the corresponding glycine residue (G375) contributes to DNA recognition through a hydrogen bond between its backbone carbonyl oxygen and the N2 amino group of a guanine base on the complementary DNA strand (Shen et al., 2020). The conservation of this glycine residue across CCT-domain proteins suggests an important role in maintaining the structural configuration required for DNA recognition.

To further assess the potential structural consequences of G659W, we employed the AlphaFold Server to predict the three-dimensional structures of wild-type Ppd-H1 and the G659W variant. Consistent with G375 in HD1, G659 is predicted to reside in a loop-turn motif (Fig. S2B), with a local prediction confidence score (plDDT) of 74.54. The absence of a side chain in glycine allows backbone conformational flexibility, whereas substitution with the bulky aromatic tryptophan might alter the local loop conformation and interfere with protein-DNA interaction (Fig. S2B). Additionally, A670 is predicted to reside in a loop immediately downstream of the core DRE (pLDDT score 67.31, Fig. S2B), raising the possibility that the A670T substitution may influence Ppd-H1 function. While biochemical analyses will be required to determine whether either substitution alters Ppd-H1 DNA-binding activity, these *in silico* structural analyses provide strong support for G659W as the primary candidate for the major functional polymorphism in the natural *ppd-H1* mutant haplotype.

### Generation of Ppd-H1^G659W^ via prime editing

To directly test the effects of the G659W substitution, we used the PE5max prime editing system (Jiang et al., 2022; Gupta et al., 2023) to introduce the corresponding G-to-T nucleotide substitution into GP-fast, a barley introgression line carrying the wild-type *Ppd-H1* allele from the winter cultivar Igri in the spring cultivar Golden Promise (GP) background (Turner et al., 2005; Gol et al., 2020) (Fig. 1A). This approach allowed us to examine the effect of G659W independently of the A670T polymorphism and other linked non-synonymous substitutions in the *ppd-H1* haplotype of Golden Promise.

**Fig. 1.**
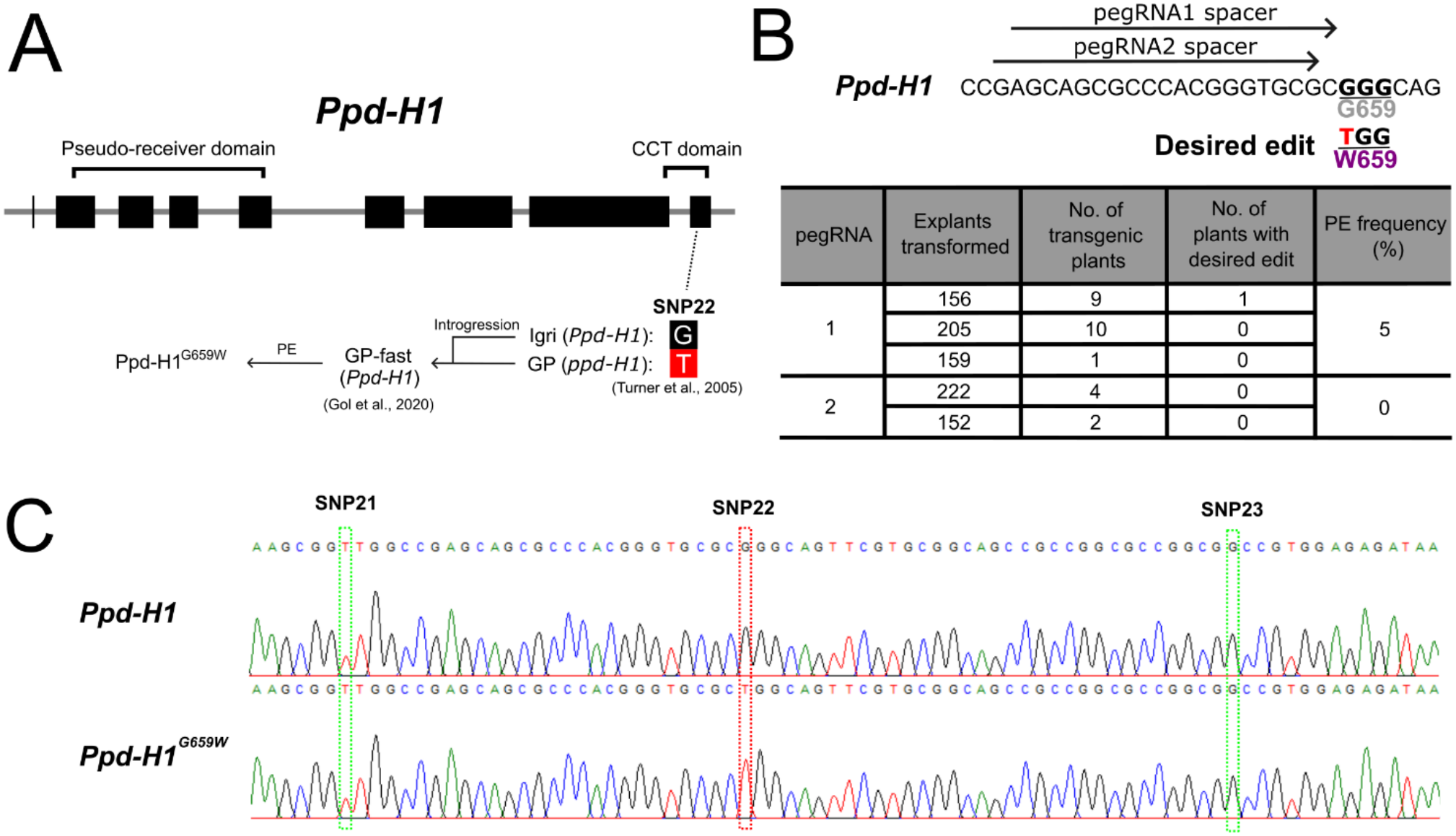
Generation of the Ppd-H1^G659W^ line using prime editing. (A) Schematic representation of the *Ppd-H1* gene structure (black rectangles represent exons), the position of the G-to-T nucleotide substitution (SNP22), and the generation of the Ppd-H1^G659W^ line. PE, prime editing. (B) pegRNA design and summary of transformation outcomes and editing efficiency. Amino acid positions are numbered according to the Ppd-H1 protein sequence from Igri. G, glycine; W, tryptophan. (C) Sanger sequencing of the target region confirming inheritance of the G-to-T substitution at SNP22 in T-DNA-free T2 progeny. Dashed boxes indicate the three polymorphic sites previously described by Turner et al. (2005): SNP21 (green), SNP22 (red), and SNP23 (green).

Across five independent transformation experiments with two prime editing guide RNAs (pegRNAs), 20 transgenic lines were recovered with pegRNA1, and 6 with pegRNA2 (Fig. 1B). Target-site genotyping identified one T0 plant homozygous for the intended nucleotide substitution (Fig. 1B), which was stably inherited in T-DNA-free T2 progeny. Sanger sequencing confirmed that the neighboring polymorphisms SNP21 (a synonymous substitution) and SNP23 (A670T) (Turner et al., 2005) remained unchanged (Fig. 1C), demonstrating precise editing of the target nucleotide without additional sequence alterations within the region. The resulting line is designated Ppd-H1^G659W^.

### The G659W substitution reconstitutes the pleiotropic effects of the *ppd-H1* allele

To determine whether G659W is sufficient to reproduce the pleiotropic effects associated with the *ppd-H1* allele, we compared flowering time, main shoot apex (MSA) development, and spike architecture across Ppd-H1^G659W^, GP-fast, GP, and *ppd-h1.1* under control (20/16 °C, day/night) and elevated (28/24 °C, day/night) temperatures.

Under control conditions, Ppd-H1^G659W^ exhibited delayed flowering, reaching awn tipping (Zadoks stage 49) approximately 19 days later than GP-fast (Fig. 2A, B). However, the edited line still flowered significantly earlier than *ppd-h1.1* and GP, by five and three days, respectively (Fig. 2B). Under elevated temperatures, the flowering-time difference between Ppd-H1^G659W^ and GP-fast increased to approximately 35 days, while no significant differences were detected among Ppd-H1^G659W^, *ppd-h1.1*, and GP (Fig. S3A). Consistent with the differences in flowering time, MSA development diverged already before spikelet induction (W1.5-W2.0) between GP-fast and Ppd-H1^G659W^ under control temperatures (Fig. 2C). At three weeks after emergence (WAE), GP-fast had reached the awn primordium stage (W5.0), whereas Ppd-H1^G659W^, GP, and *ppd-h1.1* only reached the glume to lemma-floret primordium stage (W2.5-3.0) (Fig. 2C, D). This developmental delay persisted, with Ppd-H1^G659W^ reaching anthesis (W10.0) by seven WAE, approximately two weeks later than GP-fast (Fig. 2C). However, after the lemma-floret primordium stage (W3.0), MSA development in the edited line progressed slightly faster than in GP and *ppd-h1.1*, with an advance of approximately three to four days (Fig. 2C). This difference was not observed under elevated temperatures (Fig. S3B).

**Fig. 2.**
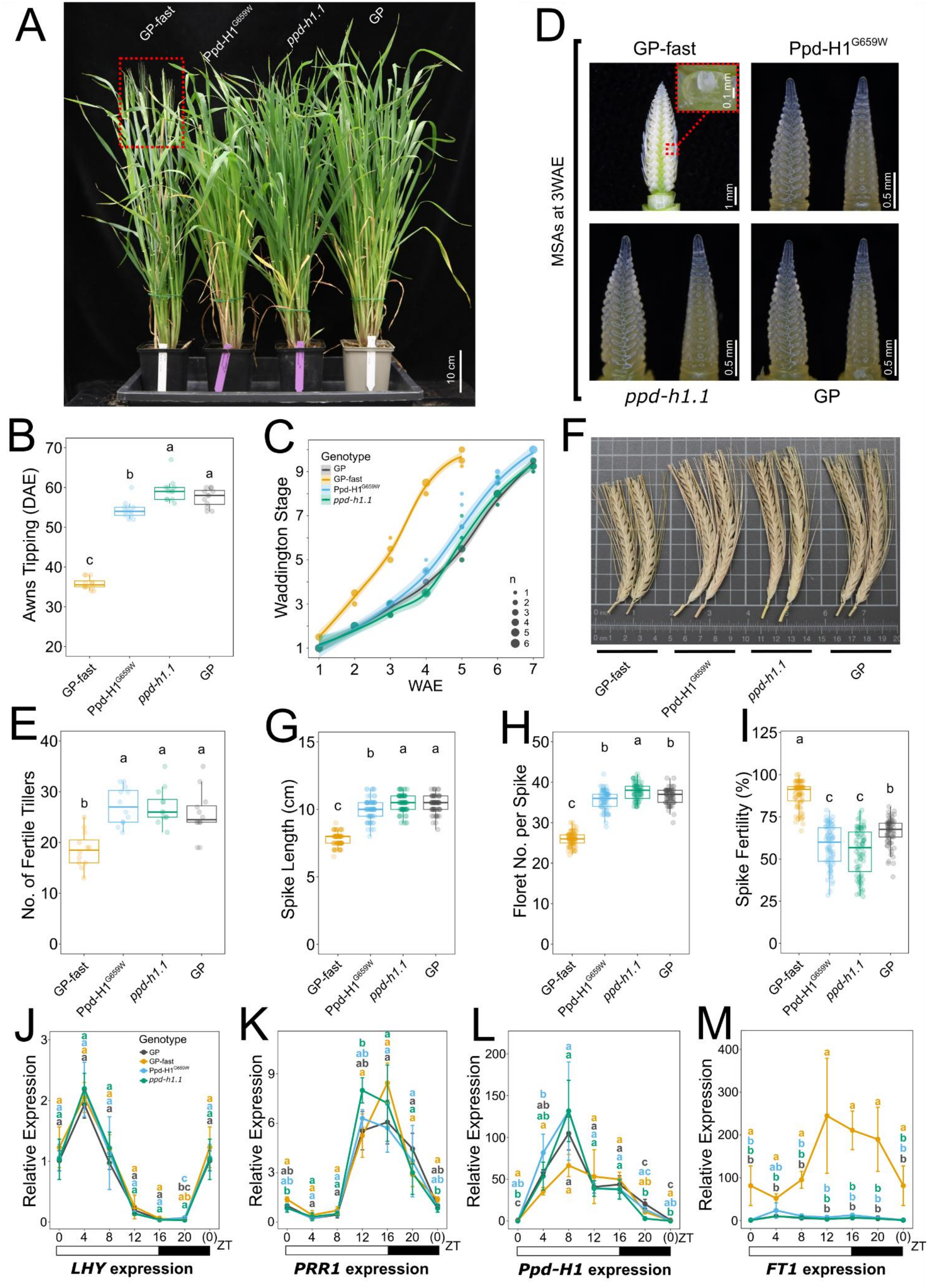
Ppd-H1^G659W^ reconstitutes the pleiotropic effects associated with natural and CRISPR-induced *ppd-H1* mutants under long-day (LD) conditions. (A) Representative plants of GP-fast, Ppd-H1^G659W^, *ppd-h1.1*, and GP at 54 days after emergence (DAE). Fully emerged spikes are visible in GP-fast (highlighted with a dashed red box), whereas awns are not yet visible in the other three genotypes. (B) Flowering time, measured as days from emergence to awns tipping (n=12). (C) Developmental progression of the main shoot apices (MSAs) from 1 to 7 weeks after emergence (WAE), assessed using the Waddington scale (n=3-7). Shaded areas represent the 95% confidence intervals of the fitted curves. (D) Representative MSA of the four genotypes at three WAE. (E) Number of fertile tillers per plant (n=12). (F) Representative mature spikes of the four genotypes. (G-I) Spike length, floret number per spike, and spike fertility at maturity (n=71-72). (J-M) Relative expression of *LHY, PRR1, Ppd-H1*, and *FT1* in leaves at 2 WAE. Samples were collected at 4-hour intervals from Zeitgeber Time (ZT) 0h to 20h. White and black bars indicate light and dark periods, respectively. Data are presented as means ± SD (n=3-4). For (B), (E), (G-I), and (J-M), significance levels were determined by one-way ANOVA followed by Tukey’s honestly significant difference (HSD) test and are indicated with different letters (*P* ≤ 0.01).

Consistent with the delays in spikelet initiation and floral development, Ppd-H1^G659W^ exhibited an increased number of fertile tillers per plant and longer spikes with more florets than GP-fast under control temperatures (Fig. 2E-H). However, spike fertility and thus relative seed set were reduced under both control and elevated temperatures (Fig. 2I, S3C). As observed for flowering time and MSA development under control temperatures, Ppd-H1^G659W^ differed slightly but significantly from *ppd-h1.1* in spike length and floret number per spike under control temperatures (Fig. 2G, H).

To investigate whether delayed reproductive development was associated with altered expression of flowering-time and core clock genes, we quantified diurnal expression of *FT1, Ppd-H1*, the morning-expressed clock gene *LATE HYPOCOTYL* (*LHY)*, and the evening-expressed clock gene *PRR1* in leaves collected at two WAE under LD conditions and control temperatures. The expression peak time and amplitudes of *LHY* (ZT4), *Ppd-H1* (ZT8), and *PRR1* (ZT12-16) were not significantly different across the four genotypes (Fig. 2J-L). In contrast, the expression of the florigen *FT1* was significantly reduced in Ppd-H1^G659W^ compared to GP-fast, and was not significantly different from that in *ppd-h1.1* and GP (Fig. 2M). These findings indicate that G659W strongly impairs Ppd-H1-dependent promotion of *FT1* expression under LD conditions, without causing major changes in the diurnal expression profiles of the core clock genes, consistent with previous reports on natural *ppd-H1* mutants (Campoli et al., 2012; Lan et al., 2025).

## Conclusions

Overall, our results provide direct experimental evidence that the naturally occurring G659W substitution within the conserved CCT domain is sufficient to strongly impair Ppd-H1 activity and reconstitute the pleiotropic effects of the *ppd-H1* mutant in Golden Promise under LD conditions, establishing G659W as the major functional variant underlying natural *Ppd-H1* variation in barley. However, small but significant differences in flowering time and spike architecture remained between Ppd-H1^G659W^ and the natural or CRISPR-induced *ppd-H1* mutants under control temperatures, suggesting that additional non-synonymous polymorphisms present in the natural *ppd-H1* haplotype may contribute to the observed differences. A670T, located within a predicted loop immediately downstream of the core DRE, might additionally fine-tune Ppd-H1 function (Fig. S2B). Additionally, our study demonstrated the utility of the PE5max prime-editing system for generating precise, heritable allelic modifications in barley, resolving causal genetic variations that are difficult to dissect through conventional genetic crosses. This work further highlights the potential of precision gene editing to efficiently introduce beneficial naturally occurring mutations into barley germplasm, facilitating genetic improvement and breeding.

## Supplementary data

Fig. S1. Sequence variation between *Ppd-H1* from Igri and *ppd-H1* from Golden Promise.

Fig. S2. Conservation of G659 within the CCT domain and AlphaFold-predicted structures of Ppd-H1 and the G659W variant.

Fig. S3. Ppd-H1^G659W^ reconstitutes the phenotypes of *ppd-H1* mutants under elevated temperatures and LD conditions.

## Acknowledgments

We are grateful to Prof. Dr. Bing Yang for kindly sharing the PE5max system, and to Dr. Laura Redzich and Dr. Uriel Urquiza for their assistance in designing the pegRNA. We also thank Dr. Dominik Brilhaus for his support in data management and the deposition of FAIR data through DataPLANT.

## Author contributions

SL, AW, and MvK conceived and designed the research. SL designed the pegRNAs; SL and GA cloned the prime editing constructs; GB carried out plant transformations and genotyping; SL, MM, and AW conducted phenotypic comparisons and molecular analyses; TR performed RNA extraction and qRT-PCR. SL and MvK wrote the manuscript, with input from all authors.

## Conflict of interest

No conflict of interest declared.

## Funding

This work was supported by the European Research Council (ERC) under the European Union’s Horizon Europe research and innovation programme (PERLIFE, No. 101002085), the Deutsche Forschungsgemeinschaft (DFG) under Germany’s Excellence Strategy—EXC-2048/1—Project ID: 390686111, grant KO3498/13-1, the DFG Research Unit FOR5235 “Cereal Stem Cell Systems” (CSCS) (KO 3498/16-1, AOBJ: 680652).

## Data availability

The FAIR data supporting the findings of this work are available at DataPLANT (Weil et al., 2023) under the DOI: https://doi.org/10.60534/zp2hd-2g013.

---

**Fig. S1.**
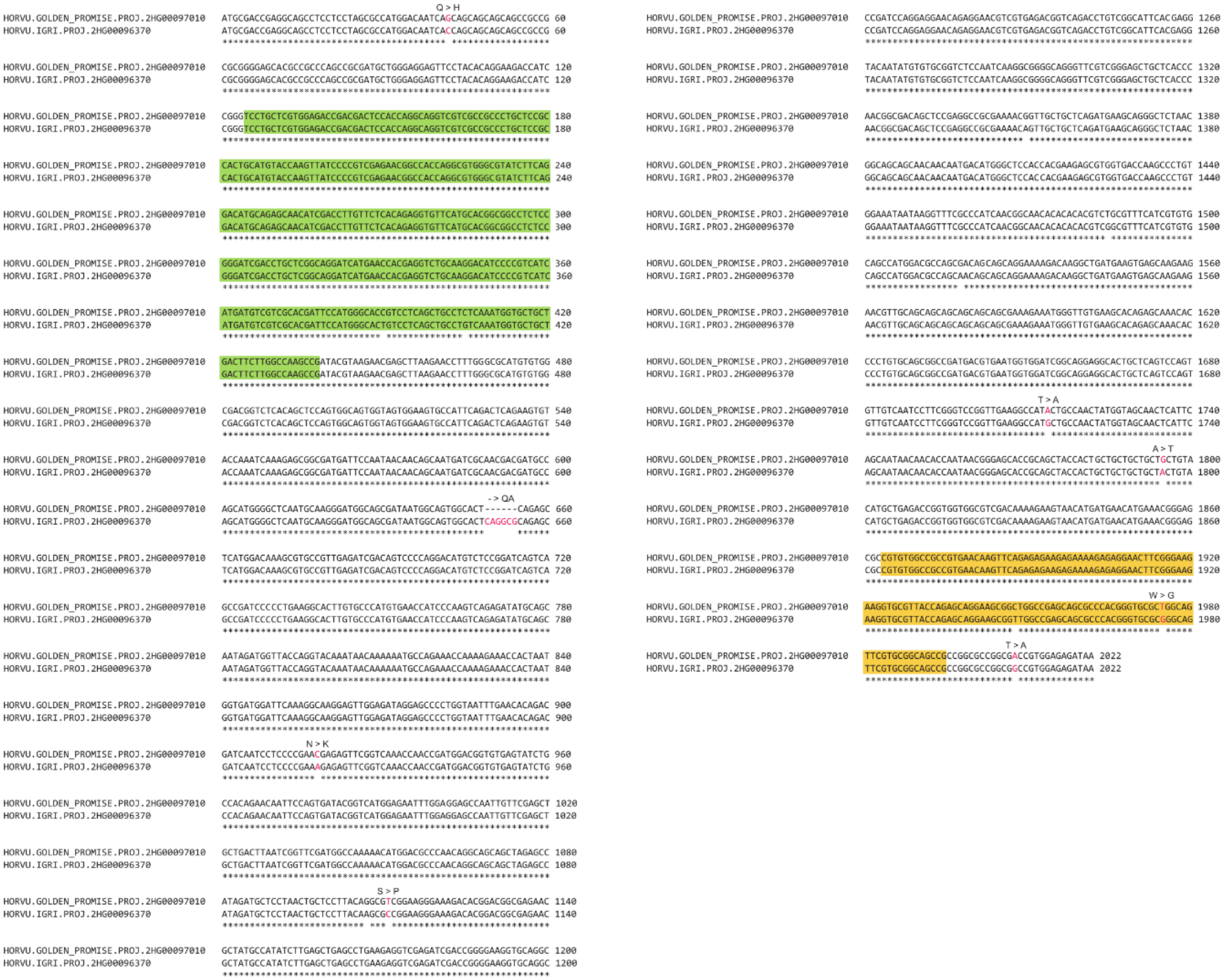
Sequence variation between the *Ppd-H1* allele from Igri and the *ppd-H1* allele from Golden Promise. Coding DNA sequence (CDS) alignment of the two alleles revealed seven non-synonymous SNPs and one 6-bp deletion. Identical nucleotides are indicated by asterisks. Corresponding amino acid substitutions and the deletion are shown above the respective polymorphic sites. The conserved pseudo-receiver and CCT domains are highlighted in green and yellow, respectively.

**Fig. S2.**
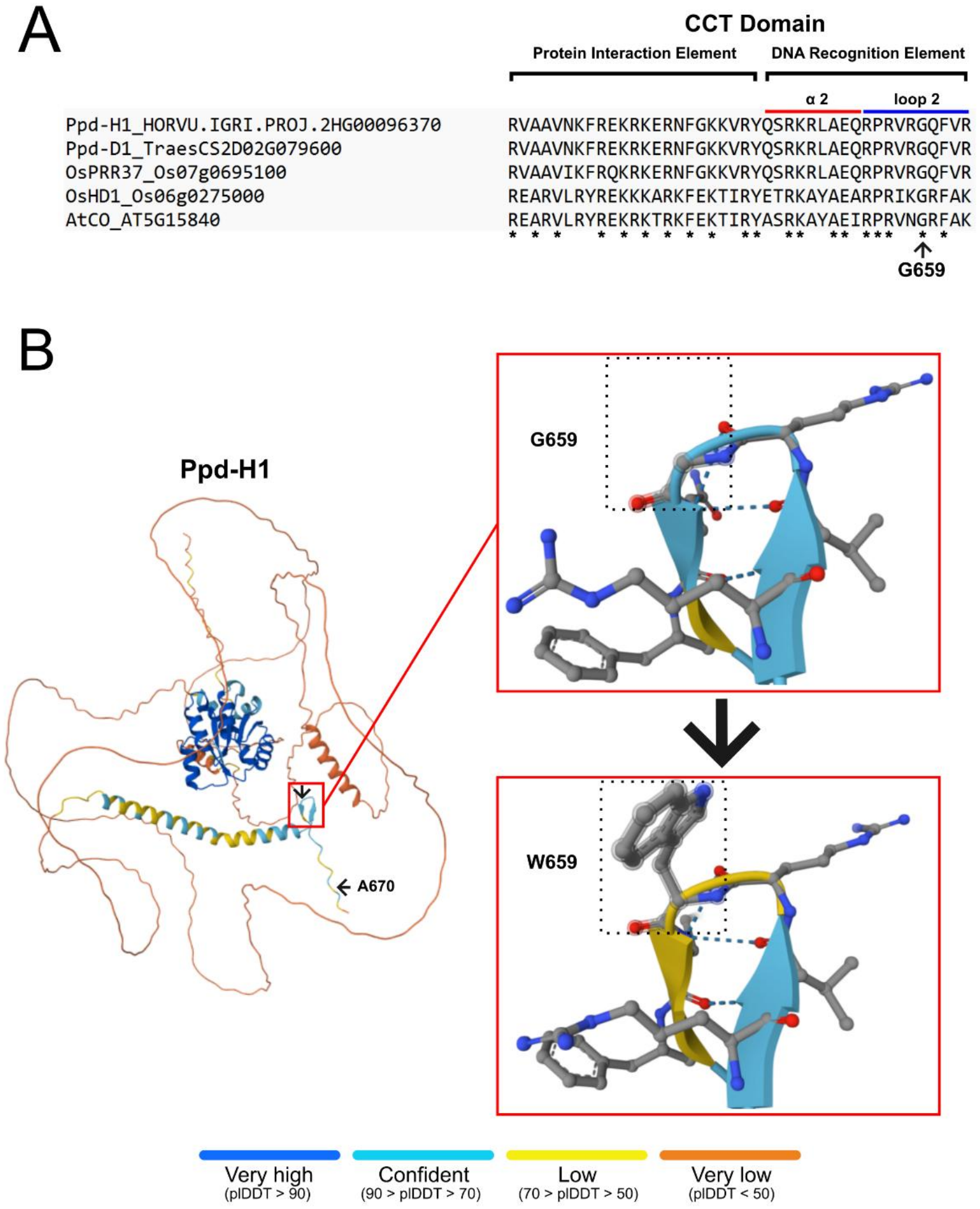
Conservation of G659 within the CCT domain and AlphaFold-predicted structures of Ppd-H1 and the G659W variant. (A) Multiple sequence alignment of the CCT domain across barley Ppd-H1, wheat Ppd-D1, rice OsPRR37, rice OsHD1, and Arabidopsis AtCO using CLUSTALW. Conserved residues within the protein interaction element (PIE) and DNA recognition element (DRE) are indicated by asterisks. The α-helix and loop regions within the DRE are highlighted in red and blue, respectively. Amino acid positions are numbered according to the Ppd-H1 protein sequence from Igri. (B) AlphaFold-predicted structures of Ppd-H1 (left). Enlarged views show the local structure surrounding residue G659 (top right) or W659 (bottom right). Per-residue predicted local distance difference test (plDDT) scores are color-coded as indicated.

**Fig. S3.**
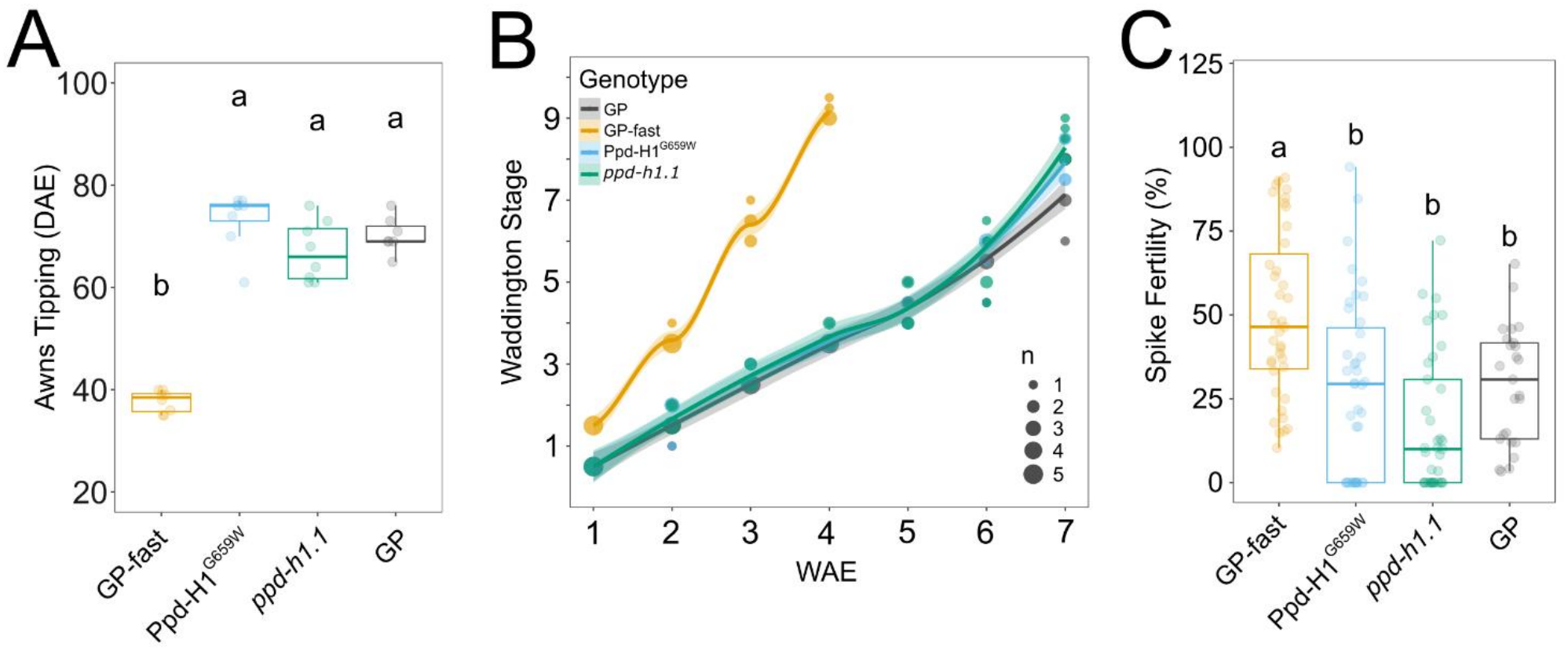
Ppd-H1^G659W^ reconstitutes the phenotypes of *ppd-H1* mutants under elevated temperatures and LD conditions. (A) Flowering time, measured as days from emergence to awns tipping (n=7-8). (B) Developmental progression of the MSAs across GP-fast, Ppd-H1^G659W^, *ppd-h1.1*, and GP from 1 to 7 weeks after emergence (WAE) (n=5-6). Shaded areas represent the 95% confidence intervals of the fitted curves. (C) Spike fertility at maturity (n=25-39). For (A) and (C), significance levels were determined by one-way ANOVA followed by Tukey’s honestly significant difference (HSD) test and are indicated with different letters (*P* ≤ 0.01).

## Notes

### Competing Interest Statement

The authors have declared no competing interest.

## References

Abramson J, Adler J, Dunger J, et al. 2024. Accurate structure prediction of biomolecular interactions with AlphaFold 3. Nature 630, 493–500, 10.1038/s41586-024-07487-w

Buchmann G, Haraldsson EB, Schüller R, Rütjes T, Walla AA, von Korff M, Liu S. 2026. Golden Promise-rapid, a fast-cycling and transformable barley genotype. Journal of Experimental Botany 77, 4328–4336, 10.1093/jxb/erag197

Campoli C, Shtaya M, Davis SJ, von Korff M. 2012. Expression conservation within the circadian clock of a monocot: natural variation at barley Ppd-H1affects circadian expression of flowering time genes, but not clock orthologs. BMC Plant Biology 12, 97, 10.1186/1471-2229-12-97

Digel B, Pankin A, von Korff M. 2015. Global transcriptome profiling of developing leaf and shoot apices reveals distinct genetic and environmental control of floral transition and inflorescence development in barley. The Plant Cell 27, 2318–2334, 10.1105/tpc.15.00203

Digel B, Tavakol E, Verderio G, Tondelli A, Xu X, Cattivelli L, Rossini L, von Korff M. 2016. Photoperiod-H1 (Ppd-H1) Controls Leaf Size. Plant Physiology 172, 405–415, 10.1104/pp.16.00977

Ejaz M, von Korff M. 2016. The Genetic Control of Reproductive Development under High Ambient Temperature. PLANT PHYSIOLOGY 173, 294–306, 10.1104/pp.16.01275

Gol L, Haraldsson EB, von Korff M. 2020. Ppd-H1 integrates drought stress signals to control spike development and flowering time in barley. Journal of Experimental Botany 72, 122–136, 10.1093/jxb/eraa261

Gupta A, Liu B, Chen Q, Yang B. 2023. High-efficiency prime editing enables new strategies for broad-spectrum resistance to bacterial blight of rice. Plant Biotechnology Journal 21, 1454–1464, 10.1111/pbi.14049

Hensel G, Valkov V, Middlefell-Williams J, Kumlehn J. 2008. Efficient generation of transgenic barley: The way forward to modulate plant–microbe interactions. Journal of Plant Physiology 165, 71–82, 10.1016/j.jplph.2007.06.015

Jayakodi M, Lu Q, Pidon H, et al. 2024. Structural variation in the pangenome of wild and domesticated barley. Nature 636, 654–662, 10.1038/s41586-024-08187-1

Jiang Y, Chai Y, Qiao D, et al. 2022. Optimized prime editing efficiently generates glyphosate-resistant rice plants carrying homozygous TAP-IVS mutation in EPSPS. Molecular Plant 15, 1646–1649, 10.1016/j.molp.2022.09.006

Lan T, Walla A, Karışan KEÇ, et al. 2025. PHOTOPERIOD 1 enhances stress resistance and energy metabolism to promote spike fertility in barley under high ambient temperatures. PLANT PHYSIOLOGY 197, kiaf118, 10.1093/plphys/kiaf118

Lv X, Zeng X, Hu H, et al. 2021. Structural insights into the multivalent binding of the Arabidopsis FLOWERING LOCUS T promoter by the CO–NF–Y master transcription factor complex. The Plant Cell 33, 1182–1195, 10.1093/plcell/koab016

R Core Team. 2025. R: a language and environment for statistical computing. Vienna, Austria: R Foundation for statistical Computing. https://www.R-project.org/

Sharma R, Shaaf S, Neumann K, et al. 2025. On the origin of the late-flowering ppd-H1 allele in barley. Theoretical and Applied Genetics 138, 246, 10.1007/s00122-025-04981-1

Shen C, Liu H, Guan Z, Yan J, Zheng T, Yan W, Wu C, Zhang Q, Yin P, Xing Y. 2020. Structural Insight into DNA Recognition by CCT/NF-YB/YC Complexes in Plant Photoperiodic Flowering. The Plant Cell 32, 3469–3484, 10.1105/tpc.20.00067

Tezuka D, Cho H, Onodera H, Linghu Q, Chijimatsu T, Hata M, Imai R. 2024. Redirecting barley breeding for grass production through genome editing of Photoperiod-H1. PLANT PHYSIOLOGY 195, 287–290, 10.1093/plphys/kiae075

Turner A, Beales J, Faure S, Dunford RP, Laurie DA. 2005. The Pseudo-Response Regulator Ppd-H1 Provides Adaptation to Photoperiod in Barley. Science 310, 1031–1034, 10.1126/science.1117619

Waddington SR, Cartwright PM, Wall PC. 1983. A quantitative scale of spike initial and pistil development in barley and wheat. Annals of Botany 51, 119–130, 10.1093/oxfordjournals.aob.a086434

Weil HL, Schneider K, Tschöpe M, et al. 2023. PLANTdataHUB : a collaborative platform for continuous FAIR data sharing in plant research. The Plant Journal 116, 974–988, 10.1111/tpj.16474

Wickham H. 2016. ggplot2: Elegant Graphics for Data Analysis. Springer-Verlag New York. ISBN 978-3-319-24277-4, https://ggplot2.tidyverse.org

Zadoks JC, Chang TT, Konzak CF. 1974. A decimal code for the growth stages of cereals. Weed Research 14, 415–421, 10.1111/j.1365-3180.1974.tb01084.x

